# Spontaneous Organization of Hopfield-Like Networks in Constrained Neuronal Cultures

**DOI:** 10.64898/2026.12.17.774719

**Authors:** Hakuba Murota, Hideaki Yamamoto, Takuma Sumi, Ayumi Hirano-Iwata, Wilten Nicola

## Abstract

Neuronal networks, whether biological or artificial, retrieve stored memories from partial cues, through a process called pattern completion. The classical model for pattern completion is the Hopfield network where patterns are stored as stable attractors in symmetrically coupled artificial neural networks. Do biological neuronal networks store patterns with Hopfield-like dynamics, weights, and basins of attraction? Here, we tested this hypothesis using cultured engineered neuronal networks and computational modeling. The cultured neurons were grown in microfluidic devices that constrained their development through narrow channels for neurite growth. This diversified the neurons’ spontaneous activity and led to self-organizing assemblies. Evoked stimulation led to consistent Hopfield-like pattern completion across trials and cultures, while simulated Hopfield networks storing identical patterns reproduced evoked activity and basins of attraction. The estimated connectivity matrices in unconstrained recurrent network models fit to the data showed a strong tendency toward symmetric coupling, a key structural feature of Hopfield networks. Our work provides in vitro experimental evidence for spontaneous emergence of Hopfield-like networks and dynamics in cultured neural networks.

## Introduction

The ability to retrieve a complete memory from incomplete or corrupted sensory information is essential for adaptive behavior. A glimpse of orange and black stripes through tall grass, for example, may be sufficient to infer the presence of a concealed tiger and initiate a rapid escape. How neural circuits acquire this capacity for rapid associative memory, however, remains unclear.

At the computational level, the now classical Hopfield network provides the canonical framework for how patterns of neural activity can be stored by using symmetric connectivity matrices that store stable attractors in recurrent neural networks [1, 2]. When initialized near a stored pattern, for example, with a partial or corrupted version of the same pattern, the network evolves dynamically toward the corresponding complete representation, in a process known as pattern completion, while all initial configuration that eventually lead to a stored pattern are the pattern’s basin of attraction. Since networks settle permanently into fixed-point attractors, the Hopfield network does not fully describe biological circuits, whose activities are transient and ongoing. Nevertheless, the Hopfield network captures essential aspects of neural computation, such as memory retrieval [3, 4], perception [5, 6], prediction [7], and motor output [8, 9]. The recent proposal of modern Hopfield networks, which store far more patterns than the classical model[10] and whose update rule is equivalent to the attention mechanism of transformers[11], has also renewed interest in Hopfield networks.

At the implementational level, whether biological neural networks (BNNs) store and retrieve activity patterns through an analogous mechanism remains an open question. Experimental evidence has validated some of the core predictions of the Hopfield network. For example, bidirectional connectivity is typically upregulated in brain networks, including the hippocampal area CA3 [12], along with visual cortex [13, 14]. This supports the hypothesis that patterns are stored in a Hopfield-like manner. However, it is not yet known whether the bidirectional connectivity is symmetric in strength sufficient enough to elicit stored patterns. This also does not consider the impacts of other connection motifs which are also up- or downregulated [12, 13]. Further, the heterogeneity of neural dynamics [15] may also fail to lead to pattern completion, even with symmetric connectivity.

Here, we address these questions using in vitro neural cultures as a defined platform to directly test for Hopfield-like memory retrieval (Fig. 1). Primary rat neurons are grown in microfluidic devices that imposed modular connectivity. We show that this constraint allows spatial activity patterns to emerge through self-organization by suppressing the excessive synchrony typical of cultured networks. We then show that these patterns can be evoked from partial optogenetic cues. When these patterns were discretized and stored in a simulated Hopfield network, the model recapitulated the experimentally observed basins of attraction. Finally, recurrent neural network models trained on the evoked dynamics without symmetry constraints were found to converge onto symmetric connectivity matrices anyway. Collectively, these results support the hypothesis that BNNs self-organize to acquire Hopfield-like structures, dynamics, basins of attraction that enable pattern completion, when suitably constrained.

**Fig. 1:**
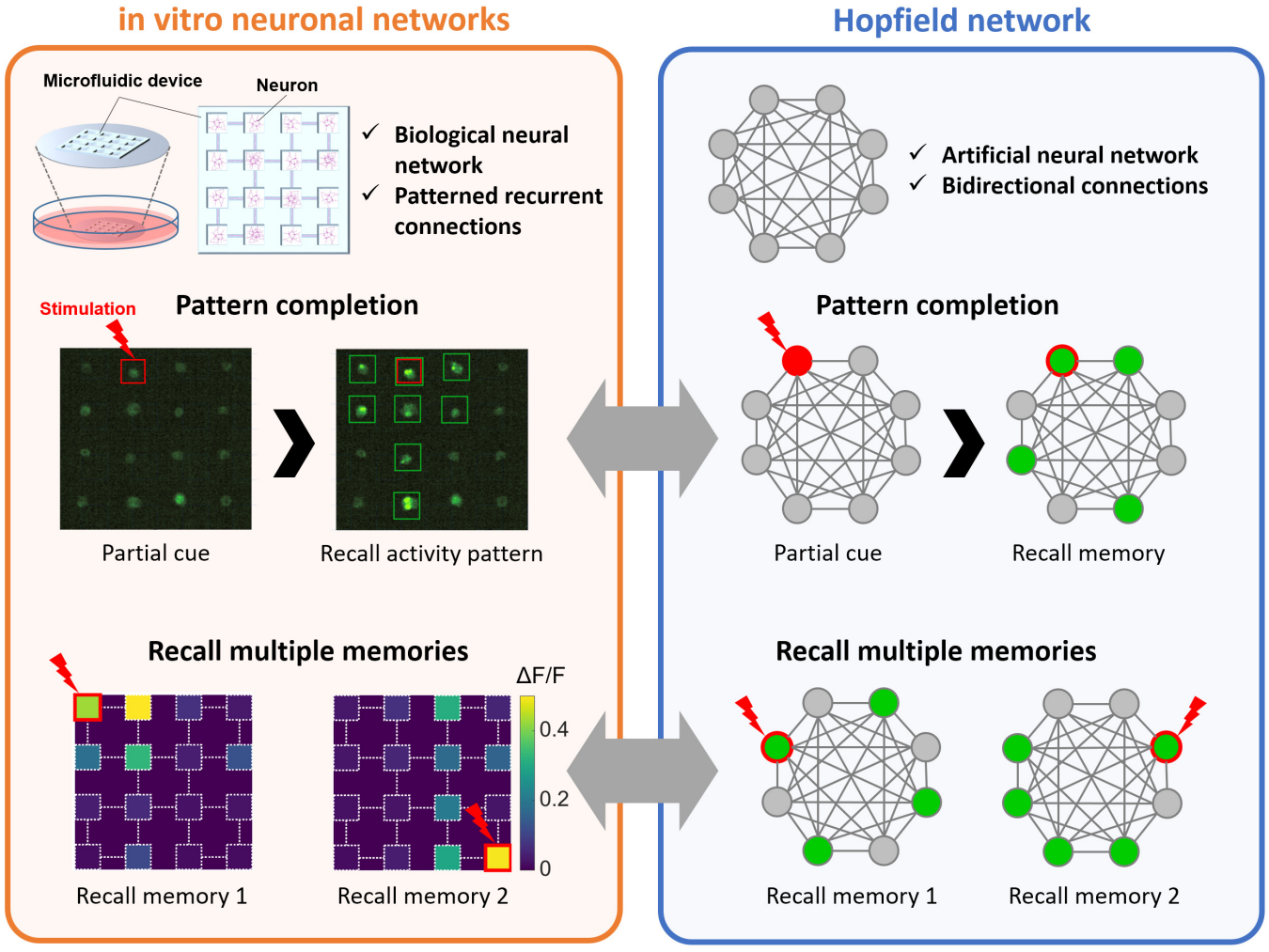
Schematic overview and concept of the study.

## Results

### Pattern completion in biological neural networks

We cultured primary rat cortical neurons on polydimethylsiloxane (PDMS) microfluidic devices and analyzed their spontaneous and stimulus-evoked activities at 14–16 days in vitro (DIV). The devices were designed with a modular structure mimicking the network topology observed in the mammalian cortex [16, 17]. Each network consisted of 16 square modules connected by microchannels (width: 2.4± 0.2 µm, height: 0.9±0.1 or 1.4 ± 0.1 µm), which constrained the connectivity between neuronal populations grown in different modules (Fig. 2a, left; [18]). The cells were transfected with the red-shifted channelrhodopsin ChrimsonR [19] and the green calcium sensor GCaMP6s [20] for optogenetic stimulation and calcium imaging, respectively. Structured illumination for the stimulation was delivered to the neurons through a digital micromirror device, illuminating structured light to the neurons (Fig. 2a). For each sample, we recorded spontaneous activity for 30 min, followed by stimulus-evoked activity for another 30 min (Fig. 2a, bottom right); for some samples, only stimulus-evoked activity was recorded. Our previous studies showed that neurons within the same module exhibit highly synchronized activity and act as a coherent population. We therefore selected two neurons from each module, converted their fluorescence intensities to relative fluorescence, and averaged their signals to obtain a representative activity trace for each module [18].

**Fig. 2:**
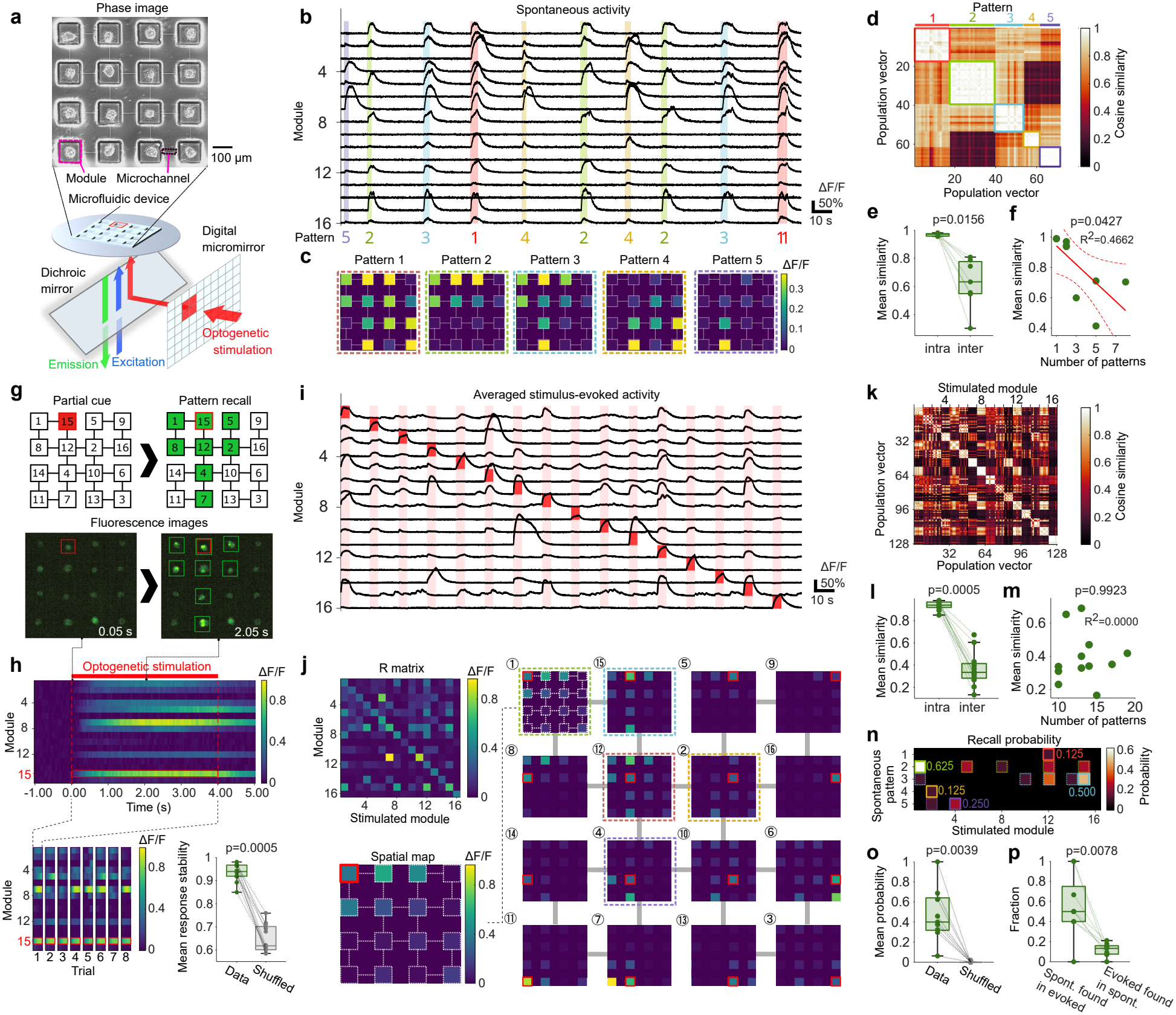
Engineered BNNs possess memory-like patterns and exhibit pattern completion. **a** Phase-contrast image of an engineered BNN and the experimental setup. **b** Spontaneous activity of a representative network. Each trace is the mean Δ*F/F* of a module. Synchronized activity events were classified into spontaneous patterns, and events assigned to each pattern are color-coded. **c** Spatial maps of detected spontaneous patterns. **d** Cosine similarity matrix between population vectors assigned to spontaneous patterns. Population vectors belonging to the same pattern are enclosed by color rectangles. **e** Mean cosine similarity between population vectors assigned to the same pattern (intra) and to different patterns (inter), averaged over patterns or pattern pairs in each network. Samples with a single spontaneous pattern were excluded (*n* = 7). **f** Mean cosine similarity between all population vectors assigned to patterns versus the number of spontaneous patterns. Red lines indicate the linear regression and its 95% confidence interval. The *p* value is for the slope of the linear regression (*n* = 9). **g** Schematic of pattern completion (top) and the corresponding phenomenon in BNNs shown by fluorescence images (bottom). The number denotes the stimulation order. **h** Top: heatmap of relative fluorescence traces across all modules when stimulating module 15. Bottom left: fluorescence heatmaps of all eight individual trials. Bottom right: Mean response stability compared with shuffled controls(*n* = 12). **i** Relative fluorescence traces of stimulus-evoked activity averaged across eight trials. Light red shading indicates the timing of optogenetic stimulation; bright red shading indicates the stimulated module. **j** Top left: R matrix, where each column represents the trial-averaged responses when stimulating the corresponding module. Bottom left: spatial map of evoked activity when stimulating module 1. Right: spatial maps of all evoked activities, each positioned at the coordinates of the stimulated module. **k** Cosine similarity matrix of single-trial population vectors of evoked activity. **l** Mean cosine similarity of evoked activities within the same stimulated module (intra) versus different modules (inter) (*n* = 12). **m** Relationship between the number of evoked patterns and mean cosine similarity across all population vectors excluding outliers. The *p* value is for the slope of the linear regression(*n* = 12). **n** Recall probability matrix. Each element represents the probability that a given spontaneous activity pattern (row) was recalled upon stimulation of a given module (column). Solid rectangles mark the maximum for each pattern, with its value annotated. Dashed rectangles indicate values higher than the shuffled mean. **o** Mean maximum recall probability versus shuffled controls (*n* = 9). **p** Fraction of spontaneous patterns also found in the evoked repertoire (left; ‘Spont. found in evoked’) and fraction of evoked patterns also found in the spontaneous repertoire (right; ‘Evoked found in spont.’) (*n* = 9). Panels **b**–**d, h** (top, bottom left), **i**–**k** and **n** show the same representative network. Dots in **e, f, h, l, m, o** and **p** represent individual networks. *P* values are from two-sided Wilcoxon signed-rank tests unless otherwise stated.

The spontaneous activity of the engineered BNNs was characterized by the presence of both globally synchronized activity and locally restricted synchronized activity with a mean correlation of 0.40 (Fig. 2b). Within this activity, recurring spatial patterns, hereafter referred to as “spontaneous patterns” could be detected by clustering population vectors, each representing the relative fluorescence of the 16 modules averaged over one synchronized event (Fig. 2c; see Methods section for details). The networks exhibited 3.2 ± 2.3 patterns on average (mean±SD, *n* = 9 recordings from 9 independent cultures). Such embedding of multiple spontaneous patterns was not observed in cultures prepared with larger microchannels (width: 3.8 µm, height: 1.4 µm) which exhibited highly correlated activity (Fig. S1). This points to the importance of constraining neural connectivity with appropriately designed microfluidic devices in BNN cultures.

To assess whether these patterns can be interpreted as attractors within the network, we examined their stability by computing the cosine similarity between population vectors assigned to each pattern. As shown in the similarity matrix of the representative network, each pattern recurred with a reproducible spatial profile and was clearly separable from those of other patterns (Fig. 2d). This characteristic was consistent across networks, as quantified by the mean within-pattern and between-pattern similarities (Fig. 2e). Furthermore, similarity between population vectors decreased as the number of patterns increased, indicating that networks possessing multiple memory-like patterns encode not only similar but also spatially diverse memories (Fig. 2f, *R*^2^ = 0.4662, *p* = 0.0427). These results suggest that the BNNs possess multiple distinct self-organized patterns that reactivate spontaneously.

In order to examine whether the BNNs exhibit pattern completion, we delivered a partial cue to the network and recorded neural responses. By analogy with the Hopfield network, the stimulation of a single module can be regarded as a partial cue, and the recall of specific neural activity as pattern completion (Fig. 1), while the entire set of initial cues that lead to a pattern being completed is the basin of attraction.

During the recording, the neuronal populations in each module were stimulated individually and sequentially in the designated order (Fig. 2g). For each stimulation, patterned light was delivered for 4 s at a duty cycle and repetition rate of 5% and 10 Hz, respectively (see Methods section for details). The whole sequence of stimulating all 16 modules was repeated eight times.

Stimulation of a single module in the BNNs reliably evoked a specific activity pattern. As shown for a representative module in Fig. 2h (top), activity in the stimulated module began immediately after stimulus onset, followed by activation of neighboring modules within approximately 300 ms. Importantly, similar activity was evoked in the other trials (Fig. 2h, bottom left). Response stability (see Methods section for details) ranged from 0.85 to 0.98 and was higher than that of shuffled data (Fig. 2h, bottom right).

The spatial distribution of the evoked activity differed clearly depending on which module was stimulated. In the response matrix R, in which each column represents the trial-averaged response to stimulation of one module (hereafter, trial-averaged response), each stimulated module recruited a distinct subset of the other modules (Fig. 2i, j). Whereas responses to repeated stimulation of the same module were highly similar (Fig. 2h), stimulation of different modules induced spatially distinct activity patterns, as revealed by the cosine similarity between single-trial population vectors of evoked activity (Fig. 2k, l). In contrast to the trend observed in spontaneous activity, there was no clear relationship between number of evoked patterns and mean similarity of evoked activities (Fig. 2m), suggesting that the size of the evoked pattern repertoire is not detectably related to the spatial diversity of evoked responses.

Finally, we examined whether spontaneous patterns were recalled by stimulation of specific modules (see Methods). In the representative network, all five observed spontaneous patterns were recalled by stimulation of modules with the maximum recall probability ranging from 0.125 to 0.625 (Fig. 2n). The mean value of maximum recall probability was significantly higher than in shuffled data (Fig. 2o; *p* = 0.0039, two-sided Wilcoxon signed-rank test). The fraction of spontaneous patterns also found in the evoked repertoire (mean: 0.55) was significantly higher than the fraction of evoked patterns found in the spontaneous repertoire (mean: 0.12) (Fig. 2p), suggesting that spontaneous activity is mainly a subset of evoked activity. Together, these results indicate that the engineered BNNs self-organize multiple activity patterns, some of which can be recalled by specific cues, suggesting the presence of content-addressable memories to support pattern completion.

### Simulated Hopfield networks mimic pattern completion in BNNs

We next asked whether the pattern completion observed in the BNNs can be reproduced by a Hopfield network. To this end, we constructed a Hopfield network from the experimentally recalled patterns and simulated its response to partial cues that mimicked the optogenetic stimulation. To construct the weights, the R matrix was symmetrized and binarized into inactive (0) and active (1) states (Fig. 3a, b), and the unique patterns *ξ*^(*k*)^ were extracted from the resulting matrix (Fig. 3c, d). The simulation consisted of weight construction, followed by updating of the states (Fig. 3e). The weights were defined as in Eq. (1).

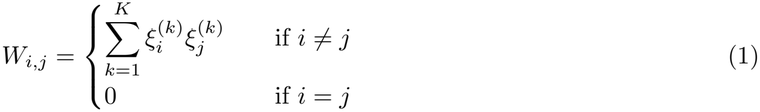

**Fig. 3:**
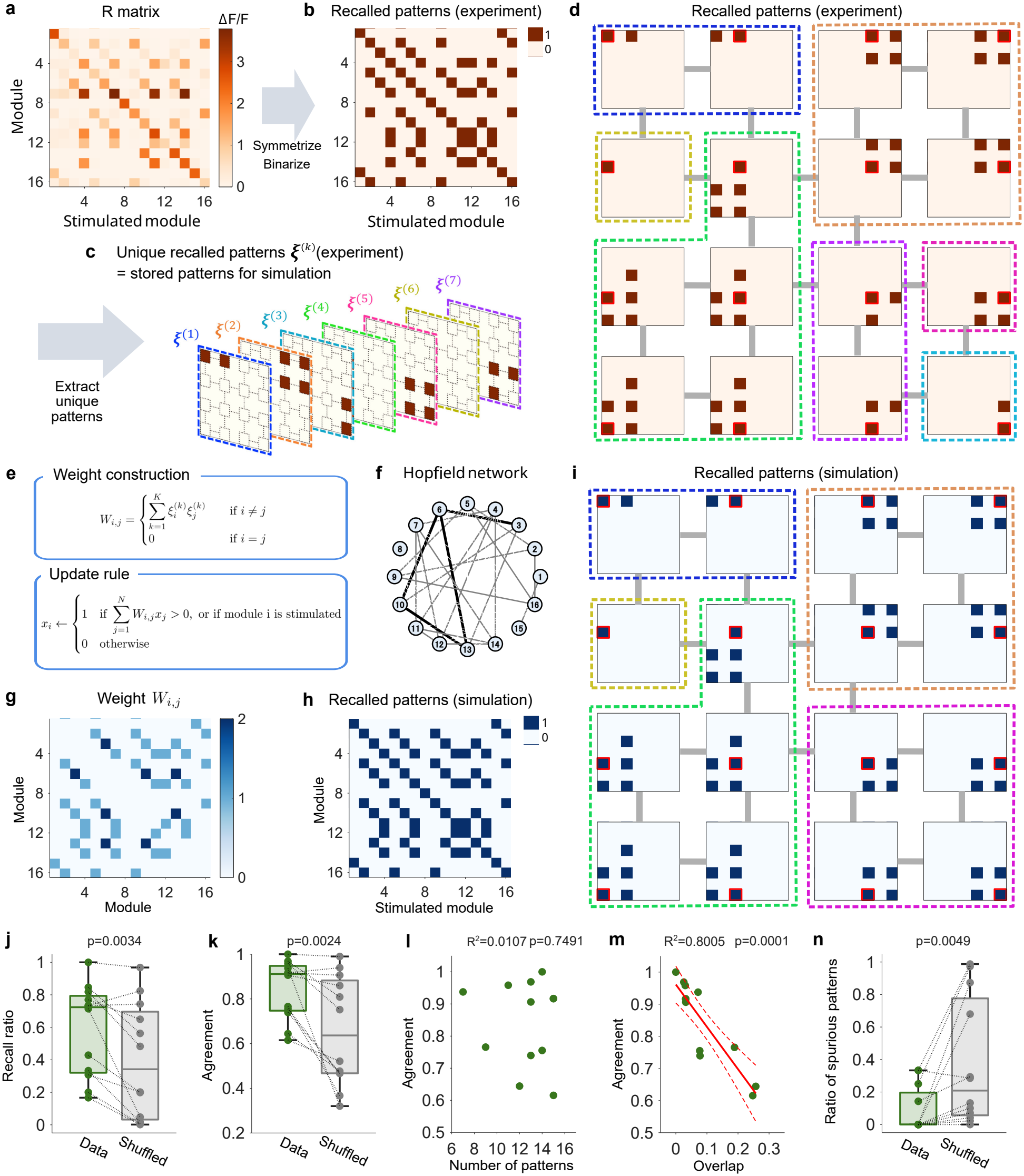
Simulation of Hopfield networks. **a–c** Preparation of unique patterns used in the Hopfield network simulation. **d** Spatial maps of recalled patterns in the experiment, binarized version as shown in Fig. 2j right. Each column of **b** was mapped onto its corresponding spatial coordinates and positioned at the location of the stimulated module. Columns yielding identical patterns are surrounded by dashed lines of the same color. **e** Equations used in the Hopfield simulation. Top: weight matrix construction rule. Bottom: state update rule. **f** Schematic of the Hopfield network. Each node represents a numbered module. Edges represent synaptic weights, with line thickness and shading reflecting weight strength. **g** Weight matrix *W*_*i,j*_ of the representative sample, constructed from the unique recalled patterns shown in **c. h** Recalled patterns from the Hopfield simulation in matrix form. Each column corresponds to the recalled pattern for one simulation. **i** Spatial maps of recalled patterns in the Hopfield simulation, displayed in the same format as **d. j** Recall ratio of the Hopfield simulation compared with shuffled controls. Each dot represents an individual sample (*n* = 12). **k** Agreement of recalled patterns between the experiment and the Hopfield simulation, compared with shuffled controls. **l** Agreement of recalled patterns as a function of number of unique patterns. **m** Agreement of recalled patterns as a function of overlap. The red line and dashed red lines denote the regression line and 95% confidence interval, respectively. **n** Ratio of spurious patterns in the Hopfield simulation compared with shuffled controls. *P* values are from two-sided Wilcoxon signed-rank tests (**j, k, n**) or linear regression (**l, m**).

where *K* is the number of unique patterns, and 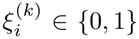 is the state of module *i* in the *k*-th pattern. The weights were constructed such that connections between modules that were co-active in each pattern were strengthened; consequently, the weight was symmetric *W*_*i,j*_ = *W*_*j,i*_ (Fig. 3f, g). Note that this version of the Hopfield network differs from the classical ones as the transfer function is exclusively non-negative, which is a feature of neuronal firing rates. This implies that all weights are also non-negative. The state of each module, *x*_*i*_ ∈ {0, 1}, was then updated asynchronously as:

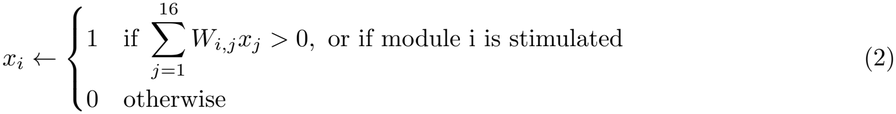

To mimic optogenetic stimulation, the state of the stimulated module was held at 1. The converged state for each single-module stimulation was defined as the recalled pattern of the simulation (Fig. 3h, i).

We found that the Hopfield network could recall, on average, more than half of the experimental patterns from single-module cues (Fig. S2). In the representative sample, five out of seven unique patterns in the experiment were recalled in the simulation (Fig. 3d, i). Across samples, the recall ratio, defined as the fraction of stored patterns (here, the extracted unique patterns) that were correctly recalled, was significantly higher than that of shuffled controls (data: 0.59 ± 0.28, shuffled: 0.39 ± 0.35, mean ± SD) (Fig. 3j).

Since the recall ratio counts only exact matches, to evaluate cases in which the recalled patterns were similar but not identical, we computed the Jaccard index between the experimental and simulated patterns for each of the 16 stimulated modules and averaged these values to obtain the *agreement* index. We found that the agreement of the data was significantly higher than that of shuffled controls (Fig. 3k). This suggests that the BNNs and the Hopfield network have similar basins of attraction.

However, agreement values varied considerably across samples (0.62–1.00). In Hopfield networks, recall becomes harder as the number of stored patterns and the overlap between them increase [2]. We therefore analyzed how agreement depended on these two factors. While there was no significant relationship between the agreement and the number of patterns (Fig. 3l), the overlap, defined as the mean Jaccard index between stored patterns, was negatively correlated with agreement (Fig. 3m; *R*^2^ = 0.8005, *p* = 0.0001). Thus, the variability in agreement was largely explained by how strongly the stored patterns overlapped, rather than by how many patterns were stored. This ability to keep overlapping patterns distinct, which the simplified model lacks, may thus be a unique property of biological networks.

Finally, we asked whether the Hopfield network constructed from the experimental patterns also produced patterns that were not observed experimentally. Such spurious patterns, which are stable states that do not correspond to any stored pattern, are known to arise in Hopfield networks when the stored patterns overlap. The ratio of spurious patterns, defined as the number of spurious patterns divided by the total number of patterns recalled in the simulation, was significantly lower than that of the shuffled surrogates (Fig. 3n).

Taken together, these results suggest that the pattern completion observed in BNNs is consistent with the attractor dynamics described by the Hopfield model and that BNNs may offer additional advantages, such as keeping overlapping patterns distinct.

### Mechanisms of self-organization of Hopfield-like dynamics

While our previous analysis supports Hopfield-like dynamics in biological neural networks through a direct comparison, it also assumes the weights are symmetric through the Hopfield model. Do symmetric weights and Hopfield dynamics emerge without a priori assuming them in a computational model? To test this hypothesis, we constructed recurrent neural networks (RNNs) as a mechanistic model of in vitro neuronal networks (Fig. 4a). As in the preceding section, neurons within a module were treated as a single node, and weights denote the coupling strength between nodes. The RNN model incorporates a slow adaptation variable to capture experimentally observed transient and ongoing dynamics beyond the fixed-point dynamics of the Hopfield model. The network equations are given by:

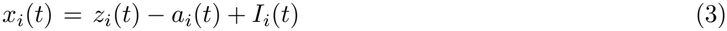

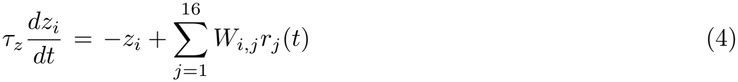

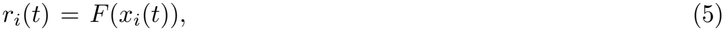

**Fig. 4:**
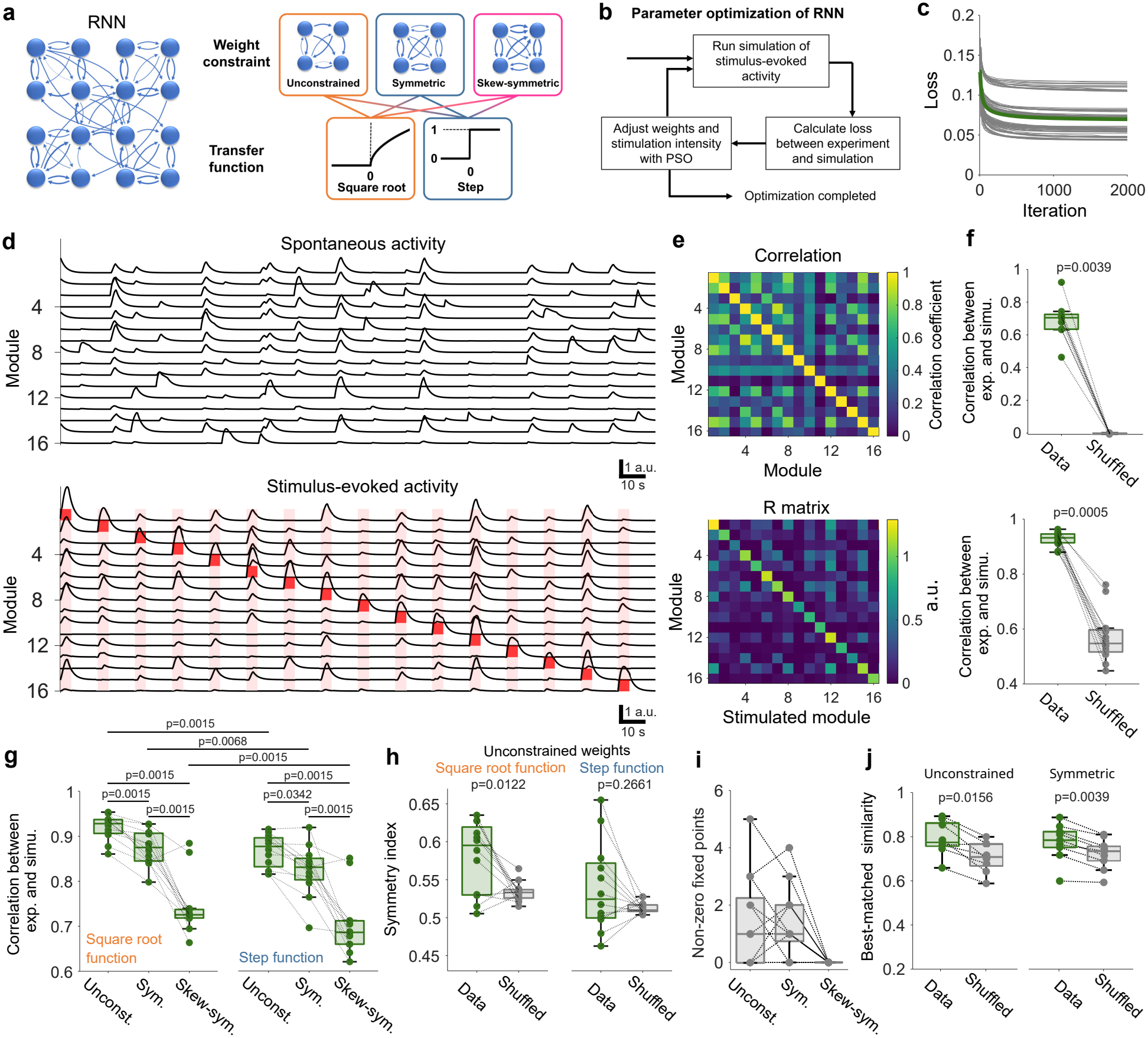
In silico modeling with RNNs. **a** Schematic of the RNN architecture (left) and the six conditions defined by combinations of weight constraints and transfer functions (right). **b** Procedure of the RNN parameter optimization. **c** Convergence of the best loss value across PSO iterations. Gray lines indicate individual simulations; the thick green line denotes the mean across all simulations. **d** Simulated fluorescence traces of the same representative sample as in Fig. 2d, during spontaneous (top) and stimulus-evoked activity (bottom). **e** Correlation coefficient matrix of simulated fluorescence traces during spontaneous activity (top), and R matrix derived from stimulus-evoked activity (bottom). **f** Similarity between experimental and simulated activities, evaluated by the correlation between correlation matrices during spontaneous activity (top; *n* = 9) and between R matrices during stimulus-evoked activity (bottom; *n* = 12). **g** Correlation between experimental and simulated R matrices for the six conditions. Comparison across weight constraints within each transfer function: Friedman test with post hoc Wilcoxon signed-rank tests (Holm-corrected). Comparison between transfer functions within each weight constraint: Wilcoxon signed-rank tests (Holm-corrected across weight constraints). **h** Symmetry index of optimized weight matrices under the unconstrained condition for the square root function (left) and step function (right), compared with shuffle controls. (*n* = 12). **i** Number of non-zero fixed points in the fast subsystem of the best-fit step-function RNNs under unconstrained, symmetric, and skew-symmetric weight constraints. **j** Mean best-matched cosine similarity between non-zero fixed-point patterns and trial-averaged responses for the unconstrained (*n* = 8) and symmetric (*n* = 9) step-function RNNs. *P* values are from two-sided Wilcoxon signed-rank tests unless otherwise stated.

where *z*_*i*_(*t*) is the recurrent input, *a*_*i*_(*t*) is the slow adaptation variable, and *I*_*i*_(*t*) is the external optogenetic input and *x*_*i*_(*t*) is the total input to node *i*. The parameter *τ*_*z*_ is the filtering time constant for ***z***(*t*). The function *F* (*x*) acts as the transfer function which converts currents (***x***(*t*)) to firing rates (***r***(*t*)). We considered two possibilities for *F* (*x*): a square-root function and a step function. Variants of RNNs with adaptation or square-root firing rates have been considered before [21, 22], with the square-root function derived as the standard firing rate for Hodgkin-Class-1 neurons near the bifurcation to firing [23]. The step function was also included to relate the RNN models to the earlier Hopfield network. The weights *W*_*i,j*_ were fit with particle swarm optimization (PSO) to reproduce the experimental data (Fig. 4b, c), and we considered three weight constraints: unconstrained, symmetric, and skew-symmetric (Fig. 4a). For the simulation of spontaneous activity, random pulse inputs were delivered as *I*_*i*_(*t*) in place of the optogenetic input.

We first examined whether RNNs constructed using the unconstrained weight and square root transfer function condition could capture the spontaneous and evoked dynamics of engineered BNNs. Spontaneous-like activity in the RNN model, simulated by applying random stimulation to the RNN (see Methods), successfully reproduced characteristics of the BNNs, including both globally and locally restricted synchronized activity (Fig. 4d (top)). In the representative sample, the mean correlation was 0.30 ± 0.01 (mean±SD over 100 simulation runs)(Fig. 4e (top)), comparable to the experimental value of 0.40 for the same sample (Fig. 2b). Comparison of the correlation coefficient between the correlation matrices of simulated and experimental spontaneous activities revealed that, despite being optimized solely on stimulus-evoked activity, the RNN also reproduced spontaneous dynamics, with correlations ranging from 0.45 to 0.90 and significantly exceeding shuffle controls (Fig. 4f, top). Analysis of stimulus-evoked activity (Fig. 4d and e (bottom)) further revealed that the R matrices between simulation and experiment were highly correlated (0.88–0.96), significantly exceeding shuffled controls (Fig. 4f, bottom). These results demonstrate that the constructed RNNs capture the key characteristics of BNNs.

We next examined how Hopfield-like weight constraints and transfer functions in RNNs affect the reproducibility of pattern completion *in vitro*. We found that, for both transfer functions, the reproducibility decreased in the order of unconstrained, symmetric, and skew-symmetric weight conditions (Fig. 4g). In particular, for both transfer functions, the mean correlation in the symmetric condition was 3.2–4.5% lower relative to the unconstrained condition, whereas it was 19.0–19.9% lower in the skew-symmetric condition. Consistent with the small difference in the symmetric condition, the weights of the unconstrained RNNs with the square root function had a mean symmetry index of 0.58 and were significantly more symmetric than shuffled controls (Fig. 4h, left; *p* = 0.0122). With the step function, the symmetry index showed a similar tendency but did not differ significantly from the shuffled controls, possibly reflecting the more binary and less flexible weight configurations characteristic of step-function dynamics. Within the same weight constraint, RNNs with the square root function consistently exhibited dynamics closer to the experimental data than those with the step function. Importantly, the symmetric network with the step transfer function, most closely resembling the Hopfield model, exhibited a mean correlation only 8.0% lower than that of the unconstrained network with the square root transfer function, the most biologically plausible condition, indicating that symmetric connectivity and step-function approximations retain reasonable accuracy.

Finally, using the step-function model, we analyzed the fixed points of the fast subsystem with activity-dependent adaptation disabled (*d*_*a*_ = 0) and in the absence of external input. Although the network was fit solely to reproduce the experimentally observed calcium dynamics, Hopfield-like attractor structure emerged within its fast recurrent dynamics. Specifically, the fitted networks exhibited non-zero fixed points (Fig. 4i), whose binary activity patterns showed significantly higher cosine similarity to the corresponding trial-averaged responses than to spatially shuffled controls (Fig. 4j), indicating that the fixed points captured the spatial organization of experimentally evoked responses. This attractor structure was preserved when the recurrent connectivity was constrained to be symmetric. The fast subsystem continued to exhibit non-zero fixed points (Fig. 4i), with similarly strong correspondence to the experimentally observed ensembles relative to spatially shuffled controls (Fig. 4j). In contrast, networks constrained to have skew-symmetric connectivity did not exhibit non-zero fixed points (Fig. 4i). Together, these results indicate that fixed points resembling the evoked responses are supported by the symmetric component of recurrent connectivity, consistent with a Hopfield-like organization.

Taken together, these results suggest that BNNs tend to develop symmetric connectivity and that their activation dynamics can be reasonably approximated by a step function, two properties that are the hallmarks of the Hopfield model. Moreover, the fitted RNN provides a mechanistic interpretation of the transient evoked dynamics observed in the cultured networks, in which fast recurrent attractor dynamics support stimulus-specific recruitment of activity patterns, while slower adaptive feedback limits the persistence of these responses.

## Discussion

Here, we used micropatterned BNNs with optogenetic stimulation to show that they grow to exhibit diverse activity patterns, which could be triggered by delivering partial cues, reminiscent of pattern completion. Notably, these assemblies formed spontaneously, and their formation was enabled by the constraints imposed onto the network connectivity. Evidence of memory-like activity and its retrieval by partial stimulation has been reported in dissociated cultures [24–26]. These studies, however, mostly relied on homogeneous cultures dominated by excessive synchrony, and distinct and macroscopically observable activity patterns such as those observed in vivo have rarely been reported. Building on these studies, we showed that constraining the network architecture with microfluidic devices allows diverse, distinct synchronized activity patterns to emerge and to be recalled by partial cues. The precise constraint was essential, as indicated by the inability of the network to store multiple patterns in cultures with wide channel devices. A Hopfield network simulated using experimentally derived weights reproduced this pattern completion. Furthermore, the modeling based on RNNs revealed that the connectivity of the engineered BNNs is biased toward symmetry and that their dynamics are reasonably well approximated by Hopfield networks.

The emergence of Hopfield-like, bidirectional connectivity is realized by the natural tendency of dissociated neurons to grow axons and dendrites in random orientations [27, 28]. Indeed, effective connectivity inferred from high-density microelectrode array (MEA) recordings of dissociated cortical cultures showed that bidirectionally connected pairs were 4–11 times more frequent than expected in a random network with the same connection probability [29]. The use of straight microchannels extracted these innate tendencies and allowed neurons to extend neurites into microchannels from both sides, and the directionality of functional coupling was nearly equal [30, 31]. Note that while our cultured networks exhibit symmetric connectivity, skew-symmetric components partially remain (Fig. 4). Asymmetric connectivity in Hopfield-type networks is known to drive transitions between stored patterns [1, 2]. Such a mechanism may account for the transient emergence of diverse activity patterns in the spontaneous activity observed here.

In neuroscience, in vitro preparations have traditionally been regarded mainly as reduced models of in vivo circuits. However, recent advances in optical physiology [19, 20], high-content electrophysiology [32], neuroengineering [33], and organoid culture [34] are opening new possibilities for harnessing them as bottom-up models of neural computation. These developments have even given rise to the concepts of synthetic biological intelligence [35, 36] and organoid intelligence [37, 38], which aim to use in vitro BNNs as computing substrates. Research in this field has followed two broad approaches. The first is reservoir computing, which treats a BNN as a dynamical system with fixed weights and trains an external readout for computation [39–44]. The second seeks to induce plasticity within the BNN itself, using designed input or closed-loop feedback stimulation based on frameworks such as the free-energy principle and reinforcement learning, to shape the network toward a desired computation [45–50]. These studies have shown that BNNs can retain a short-term memory over several tens to hundreds of milliseconds [42, 51], substitute for artificial recurrent networks for generating temporal patterns [44], act as generalization filters that facilitate categorical learning [42], and learn a goal-directed control task under closed-loop training stimulation [48, 49]. In all of these cases, the BNN serves as a processor for transforming incoming signals. The present study adds a complementary perspective by showing that BNNs can also function as a Hopfield-network analog with content-addressable memory.

While our study showed that spontaneously formed spatial activity could be recalled, the imprinting of specific patterns into the networks remains to be demonstrated. Doing so requires control over the evolution of synaptic weights, as in the Hopfield network. Recent studies have shown that the strength of connections between cultured neurons could be modified via spike-timing-dependent plasticity or Hebbian-like plasticity protocols using electrical or optogenetic stimulation [52–54]. Whether these approaches can support reliable pattern imprinting of activity patterns on the timescale of several hundred milliseconds to seconds observed in our experiment and in vivo, remains an open question. Nevertheless, our findings provide momentum toward a bottom-up understanding of learning and memory, as well as advances in biologically inspired computing.

## Methods

### In vitro BNN experiments

#### Device fabrication

Microfluidic devices were fabricated via PDMS replica molding, following our previously published protocol [18]. Briefly, the master mold was prepared by patterning two layers of SU-8 photoresist on a 2-inch silicon wafer. The first layer, containing patterns for both the reservoirs and microchannels, was formed by spin-coating a mixture of SU-8 3005 (Kayaku Advanced Materials) and *γ*-butyrolactone at 3000 rpm, followed by baking, UV exposure through a photomask using a mask aligner (MJB4, SUSS), post-exposure baking, and development in SU-8 Developer. The second layer, defining the module pattern only, was formed by spin-coating SU-8 3050 at 1500 rpm, followed by the same lithography and development procedure. PDMS (Sylgard 184, Dow), mixed at a base-to-curing agent ratio of 7.5:1 (w/w), was degassed, cast onto the mold, and cured at 70 ^°^C for 2 h. The cured PDMS was peeled off from the mold, cleaned by sonication in ethanol and then in deionized water, and sterilized under UV light for ≥30 min.

#### Cell culture

All procedures involving animal experiments and gene transfection were approved by the Tohoku University Support Center for Laboratory Animal and Gene Researches (2020AmA-001, 2026AmA-001, 2019AmLMO-001, 2021EeLMO-001). Primary rat cortical neurons were obtained from E18 embryos according to a previously published protocol [55]. Briefly, the neurons were seeded onto a poly-D-lysine (PDL)-coated coverslip attached to a microfluidic device and co-cultured with astrocyte feeder cells in 5 mL of N2 medium [MEM (11095-080, Gibco) + 10% N2 supplement [56] + 0.5 mg/mL ovalbumin (A2512, Sigma) + 10 mM HEPES]. At 4 DIV, half of the medium was removed, and the cultured neurons were transduced with adeno-associated virus vectors encoding the genetically encoded calcium indicator GCaMP6s (100843-AAV1, Addgene) [20] and the red-shifted channelrhodopsin ChrimsonR (59171-AAV1, Addgene) [19]. At 5 DIV, the medium that was removed at 4 DIV was returned to the culture, together with 1 mL of Neurobasal Plus medium [Neurobasal Plus Medium (A3582901, Gibco) + 2% B-27 Plus Supplement (A3582801, Gibco) + 0.25% GlutaMAX-I (35050-061, Gibco)]. Half of the medium was replaced with Neurobasal Plus medium at 8 DIV.

#### Calcium imaging

Neuronal activity was recorded between 14 and 16 DIV by calcium imaging. The coverslip was rinsed with HEPES-buffered saline (HBS) (128 mM NaCl, 4 mM KCl, 1 mM CaCl_2_, 1 mM MgCl_2_, 10 mM d-glucose, 10 mM HEPES, and 45 mM sucrose) and transferred to a glass-bottom dish (3960-03535, Iwaki) filled with fresh HBS. The glass-bottom dish with coverslips inside was then placed on the stage of the inverted microscope (IX83, Olympus) equipped with a 20× or 10× objective lens (numerical apertures, 0.80 and 0.40, respectively), an LED light source (Lambda HPX, Sutter Instrument), a scientific complementary metal-oxide-semiconductor camera (Zyla 4.2P, Andor), and an incubation chamber (Tokai Hit). All recordings were conducted at 37 ^°^C and 20 frames*/*s using Solis software (Andor).

A subset of the recordings was reported in our previous study [18] (1 of 9 networks for spontaneous activity and 4 of 12 for evoked activity in the narrow-channel device, and 1 of 3 for evoked activity in the wide-channel device). All other data are original to this study.

#### Optogenetic stimulation

Red light from a high-power LED (Solis 623-C, Thorlabs) was converted into a structured illumination pattern using a digital micromirror device (DMD; Polygon400-G, Mightex) and projected through the objective lens onto the neuronal network. Stimulation patterns were designed and controlled using PolyScan2 software (Mightex). Each of the 16 modules was stimulated individually and sequentially in a predetermined order (Fig. 2g). For each stimulation, the target module was illuminated for 4 s with 5-ms light pulses delivered at 10 Hz (duty cycle, 5%), followed by a 10-s interval without stimulation, resulting in an onset-to-onset interval of 14 s. The first stimulation was delivered 10 s after the start of the recording. The sequence of stimulating all 16 modules was repeated eight times, yielding eight trials per module.

#### Analysis of spontaneous activity

Neuronal activity was extracted from calcium imaging data. In each recording, regions of interest (ROIs) corresponding to individual neuronal somata (two per module) were manually selected, and the mean fluorescence intensity within each ROI was calculated for every frame to obtain fluorescence time series *F* . Subsequently, relative fluorescence signals Δ*F/F* were calculated as (*F* − *F*_0_)*/F*_0_, where *F*_0_ is the baseline fluorescence [42, 57]. To analyze neuronal activity at the module level, Δ*F/F* traces of the two neurons in each module were averaged to obtain a single trace for each module.

Spontaneous activity patterns were detected as follows. First, the derivative of each Δ*F/F* trace was calculated and smoothed with a moving average over 20 frames. Second, the frames in which the smoothed derivative exceeded a threshold of 0.03 s^−1^ for at least 250 ms were set to 1, and all other frames were set to 0. Third, the binarized derivatives were summed across modules to obtain a population activity signal. Fourth, frames in which the population activity signal was ≥ 2 (i.e., at least two modules were simultaneously active) continuously for at least 1 s (20 frames) were set to 1 and regarded as frames belonging to a synchronized event. Synchronized events truncated by the start or end of the recording were excluded from the analysis. Fifth, for each synchronized event, defined as a continuous period of frames set to 1, the Δ*F/F* of each module was averaged over the event to obtain a 16-dimensional population vector. Finally, the population vectors were clustered using density-based spatial clustering of applications with noise (DBSCAN) with the cosine distance as the metric. DBSCAN requires two hyperparameters: the neighborhood radius *ε* and the minimum number of samples required to form a dense region (*min_samples*). The min samples was set to 3, and a common *ε* was used for all samples; it was selected by maximizing the density-based clustering validation (DBCV) index [58], averaged across samples, over the range *ε* ∈ [0.001, 0.2] with a step size of 0.001. The population vectors belonging to the same cluster were averaged, and the obtained vectors were defined as ‘spontaneous patterns’. The number of clusters was taken as the number of spontaneous patterns in each sample.

The similarity between two population vectors ***x*** = [*x*_*i*_] and ***y*** = [*y*_*i*_], *S*_***xy***_, was computed using the cosine similarity

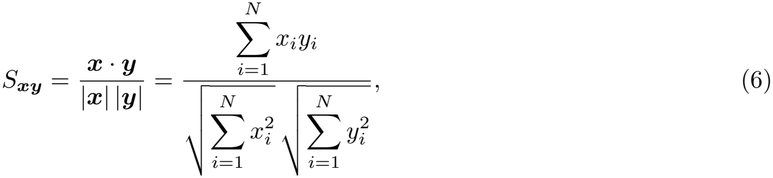

where *N* (= 16) is the number of modules.

#### Analysis of evoked activity

To analyze neuronal activity evoked by stimulation, the Δ*F/F* signals during the 4-s stimulation period were extracted for each stimulation. Each extracted Δ*F/F* was then averaged over time to obtain a 16-dimensional population vector. Eight population vectors were obtained for each stimulated module, giving 128 population vectors per sample.

For the stability analysis, the cosine similarity was computed between all pairs of population vectors evoked by repeated stimulation of the same module, resulting in an 8 × 8 cosine similarity matrix for each stimulated module. The mean of the off-diagonal elements was taken as the response stability for that module. The response stabilities of the 16 modules were then averaged to obtain the mean response stability for each sample. To generate the shuffled data, the elements of each population vector were permuted while holding the element of the stimulated module fixed, and the same analysis was applied as for the actual data. The procedure was repeated 1,000 times for each sample, and the mean of the resulting mean response stability was taken as the shuffled data.

For each stimulated module, the eight population vectors were averaged across trials to obtain the trial-averaged response to stimulation of that module. The response matrix R was then constructed by arranging the 16 trial-averaged responses as columns in order of the stimulated module index, yielding a 16 × 16 matrix whose element *R*_*i,j*_ represents the trial-averaged response of module i to stimulation of module j.

The cosine similarity between population vectors was computed as in the analysis of spontaneous activity. The evoked patterns were detected by applying DBSCAN to the 128 population vectors, with min samples and *ε* determined as for the spontaneous activity, but with *ε* optimized separately for the evoked data. The number of clusters was regarded as the number of evoked patterns, and the population vectors belonging to the same cluster were averaged to obtain each ‘evoked pattern’.

Finally, to relate spontaneous and evoked patterns, the recall probability of each spontaneous pattern upon stimulation of each module was defined as the fraction of the eight trials in which the cosine similarity between the pattern and the evoked population vector was ≥ 0.95. For each spontaneous pattern, the maximum recall probability across the 16 stimulated modules was extracted, and these maxima were averaged to obtain the mean recall probability of each sample. As a control, the elements of each evoked population vector were randomly permuted while holding the element of the stimulated module fixed, and the mean recall probability was recomputed. This procedure was repeated 1,000 times, and the mean of the 1,000 values was used as the shuffled control. To compare the spontaneous and evoked repertoires, a pattern was regarded as shared if its cosine similarity with at least one pattern of the other repertoire was ≥ 0.95. We then calculated the fraction of spontaneous patterns shared with the evoked repertoire (‘Spont. found in evoked’) and the fraction of evoked patterns shared with the spontaneous repertoire (‘Evoked found in spont.’) for each of the nine samples with both recordings.

### Hopfield network simulation and analysis

#### Hopfield network model

The Hopfield network weights were constructed from the unique patterns of the experiment. The response matrix ***R***, whose columns represent the evoked activities when the corresponding module was stimulated, was symmetrized with

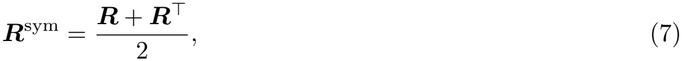

where ***R***^⊤^ is the transpose of ***R***, and ***R***^sym^ is the symmetrized R matrix. Note that this is also the symmetric component of ***R*** in the classical decomposition of matrices as symmetric/skew-symmetric sums:

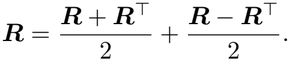

Its every element 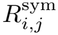 was then binarized by

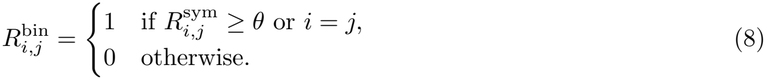

where 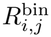 is the element of the binarized symmetrized R matrix ***R***^bin^, representing whether their bidirectional mean response 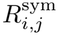 reached the threshold *θ*, determined within the range [0.2, 0.4] in steps of 0.01 for each sample to minimize the Frobenius norm of the difference ***R***^bin^ − ***R***^hop^. Subsequently, the unique columns within ***R***^bin^ corresponding to the unique evoked activities were extracted. These patterns were used as stored patterns in the context of the Hopfield network.

Based on the extracted unique patterns ***ξ***^(*k*)^, the weights of the Hopfield network were constructed by Eq. 1. The state of the Hopfield network was updated according to Eq. 2. To mimic optogenetic stimulation, the state of the stimulated module was clamped at 1 throughout the simulation, with all other modules initialized to 0. For each sample, each of the 16 modules was stimulated in turn, one module per simulation run, resulting in 16 simulations per sample. Module states were updated asynchronously: at each time step, only one module was updated, cycling sequentially from module 1 to module 16. The updates were terminated when no module changed its state over a full cycle of 16 updates, and the resulting state was regarded as the converged state. The vectors of converged states obtained from the 16 single-module stimulation runs were stacked to form the 16 × 16 response matrix of the Hopfield network, ***R***^hop^, where the element 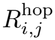 represents the converged state of module *i* when module *j* was stimulated.

#### Generation of shuffled controls in Hopfield network analysis

The shuffled controls in Fig. 3j, k, and n were generated by randomly permuting the symmetrized R matrix, *R*^sym^, while preserving its symmetry, and then applying the same pipeline as for the original data: binarization, threshold selection, extraction of unique patterns, and simulation of the Hopfield network, as described in the previous subsection. Specifically, the *N* (*N* − 1)*/*2 off-diagonal elements in the upper triangle of *R*^sym^ were randomly permuted, and the permuted values were mirrored to the lower triangle; the diagonal elements were kept unchanged. This procedure disrupts the spatial structure of the evoked activity while preserving the symmetry of the matrix and the distribution of its off-diagonal values, so that the binarized matrix contains the same number of active elements as that of the original data for any given threshold. For each shuffled matrix, the threshold *θ* was determined independently, using the same criterion as for the original data, i.e., by minimizing the Frobenius norm ∥*R*^bin^ − *R*^hop^∥_*F*_ within the range [0.2, 0.4] in steps of 0.01. For each sample, the permutation and the subsequent processing and simulation were repeated 1,000 times, and the recall ratio, agreement, and ratio of spurious patterns were computed for each repetition. The mean of each measure across the 1,000 repetitions was used as the shuffled control value for that sample.

#### Agreement analysis

The agreement was computed based on the Jaccard index.

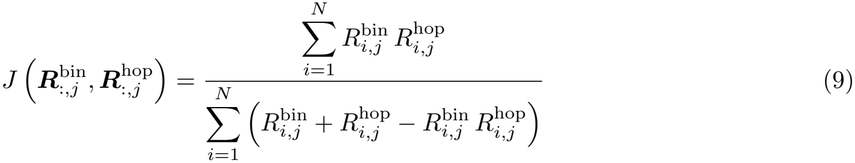

where 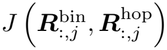 denotes the Jaccard index of the experiment and Hopfield network simulation of the evoked activity when stimulating module *j*. The agreement was then computed by averaging 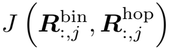 across modules.

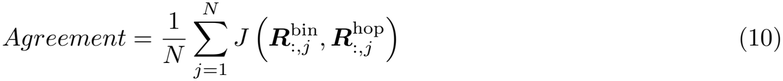

#### Overlap analysis of unique patterns

The overlap between extracted unique patterns was calculated using the Jaccard index.

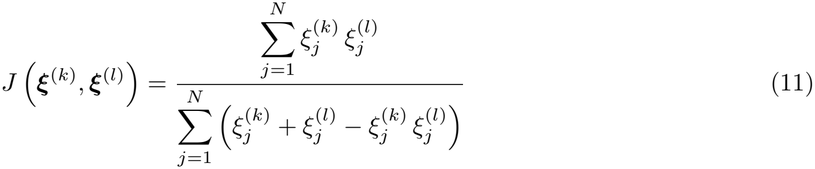

The average was taken over all Jaccard indices excluding the same patterns, and then the overlap was computed.

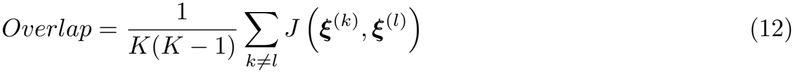

### RNN model and analysis

#### RNN model

The RNN model we developed was a rate-based model consisting of *N* = 16 modules. The weight from module *j* to module *i* is denoted *W*_*i,j*_. The current of each module *i* was updated according to:

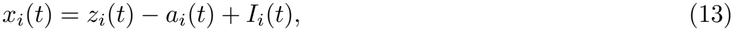

where *z*_*i*_(*t*) is the recurrent input of each module, *a*_*i*_(*t*) is an adaptation variable. *I*_*i*_(*t*) is the optogenetic input in stimulus-evoked activity simulation or random pulses in spontaneous activity simulation. In the former condition,

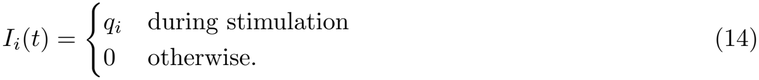

In the latter condition, transient pulse inputs were delivered to drive spontaneous activity. Each pulse was applied to a single module chosen uniformly at random, with an amplitude of 5 and a duration drawn uniformly from 0.1–5 s. Successive pulses were separated by an interval consisting of a refractory period (0.05–10 s) and an additional delay (0.05–5 s), each drawn uniformly at random, so that pulses never overlapped. The spontaneous activity was simulated for 30 min (36000 frames), matching the duration of the experimental recordings, with all variables initialized to zero.

The firing rate *r*_*i*_(*t*) was computed from *x*_*i*_(*t*) via a square root or step transfer function (in separate simulations):

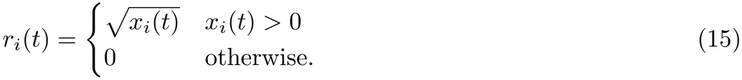

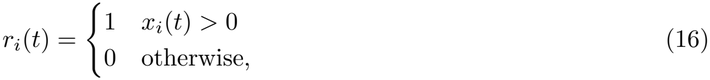

The recurrent input *z*_*i*_ and the adaptation variable *a*_*i*_ were updated at each time step Δ*t* = 0.05 s, which is aligned with the time step of the recording of the experiment, as follows:

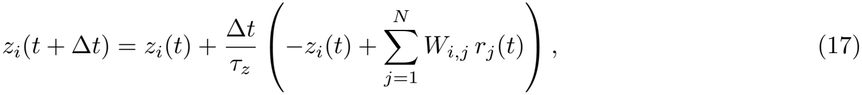

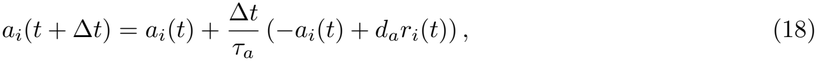

where *τ*_*z*_ = 1 s and *τ*_*a*_ = 10 s are the time constants of *z* and *a*, respectively, and *d*_*a*_ = 20 is a scalar constant governing the strength of adaptation. To compare the experimental data and RNN dynamics, the firing rate *r*_*i*_(*t*) was converted into simulated calcium signals *s*_*i*_(*t*) as follows:

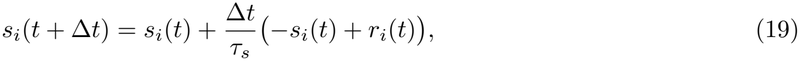

where *τ*_*s*_ = 2 s denotes the decay constant of calcium signals.

#### Weight constraints

To examine the role of weight symmetry, the weight matrix ***W*** = [*W*_*i,j*_] for the RNN simulations was optimized under three constraints: unconstrained, symmetric, and skew-symmetric. In all conditions, ***W*** was obtained from an *N* × *N* parameter matrix **Θ** as

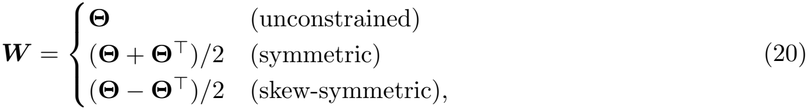

so that *W*_*i,j*_ = *W*_*j,i*_ in the symmetric condition and *W*_*i,j*_ = −*W*_*j,i*_ (hence *W*_*i,i*_ = 0) in the skew-symmetric condition. Self-connections Θ_*i,i*_ were therefore included in the unconstrained and symmetric conditions. Each weight constraint was combined with each of the two transfer functions (Eqs. 15 and 16), yielding six conditions (Fig. 4a), all optimized with the same procedure described below.

#### PSO

To optimize the RNN parameters to fit the experimental data, we used particle swarm optimization (PSO) implemented in MATLAB (<monospace>particleswarm</monospace>, Global Optimization Toolbox, MATLAB R2025b). The optimized parameters were the elements of Θ and the stimulation intensities *q*_*i*_, which were constrained to the ranges [−3, 3] and [1, 20], respectively. The PSO options were set as follows: SwarmSize = 256, MaxIterations = 2000, MaxStallIterations = 2000, FunctionTolerance = 10^−6^. The RNN was fitted to the averaged stimulus-evoked activity of each sample (Fig. 2i), obtained by aligning the Δ*F/F* traces of the eight repetitions of the stimulation sequence to the onset of their first stimulation and averaging them (*T* = 4480 frames, 224 s). The averaged trace of each module was normalized by its maximum value, yielding *y*_*i*_(*t*); traces with a maximum below 0.05 were left unnormalized. The loss function *L* was defined as the L1 norm of the difference between *y*_*i*_(*t*) and the simulated calcium signals, with an L2 regularization term on the weight parameters:

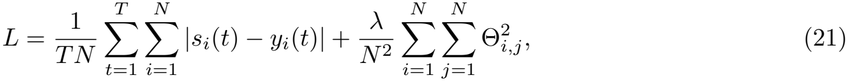

where *λ* = 0.01. PSO was performed 10 times for each sample to minimize *L*, and the model with the lowest *L* was selected as the best-fit network for each biological sample and used for the analyses shown in Fig. 4.

#### Correlation analysis between experiment and RNN

To compare the inter-modular correlations in spontaneous activity between the experimental data and the RNN simulations, a module-wise Pearson correlation was first computed for each condition. Specifically, the correlation coefficient between modules *i* and *j, C*_*i,j*_, was obtained from the relative fluorescence signals in the experimental data or simulated calcium signals in the RNNs as:

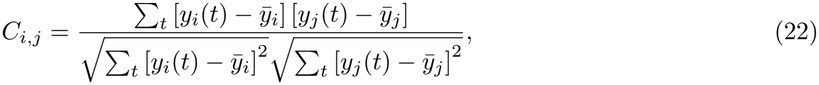

where *y*_*i*_(*t*) denote the relative fluorescence of module *i* or the simulated calcium signals *s*_*i*_(*t*) of module *i*, and 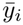 denotes the time average of *y*_*i*_(*t*). Then, the similarity between the experiment and simulation was quantified as the Pearson correlation coefficient between the corresponding off-diagonal elements of the experimental and simulated correlation matrices.

To generate shuffled data, the simulated calcium signals were independently circularly shifted in time for each module. This method disrupts the temporal relationships between modules while preserving the overall activity level of each module. Subsequently, the correlation between the experiment and simulation was computed using the same pipeline. This shuffling and calculation of correlation were repeated 1,000 times, and the mean value was used as the shuffled control.

For the stimulus-evoked activity, the R matrix was constructed using the same procedure described in *Analysis of evoked activity* for each condition. The correlation between the experiment and simulation was then quantified by computing the Pearson correlation coefficient between all corresponding elements, including the diagonals, of the two R matrices. The shuffled data was generated by the same methods used in the section *Analysis of evoked activity*. The shuffling and calculation of correlation were repeated 1,000 times, and the mean value was used as the shuffled control.

#### Weight-symmetry analysis

To evaluate the degree of symmetry in the obtained weight matrix ***W***, the symmetry index SI was defined and calculated as follows. First, the diagonal elements of ***W*** were set to zero. Second, the symmetric matrix ***S*** and the skew-symmetric matrix ***A*** were computed as:

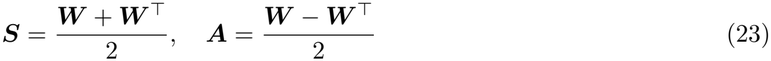

Third, the symmetry index SI was defined as:

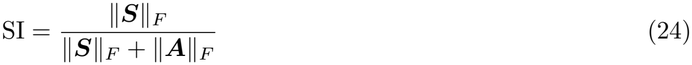

where ∥ · ∥_*F*_ denotes the Frobenius norm. SI = 1 indicates that the weight matrix is perfectly symmetric, whereas SI = 0 indicates that it is perfectly skew-symmetric. SI = 0.5 indicates that the symmetric and skew-symmetric components contribute equally.

To generate shuffled control, the off-diagonal elements of the weight matrix were randomly permuted while the diagonal elements were kept unchanged. This method disrupts the structured connectivity of the weight matrix while preserving the overall distribution of weight values. This permutation was repeated 1,000 times, and the mean SI across the 1,000 permuted matrices was used as the shuffled control.

#### Fixed-point analysis

Fixed-point analysis was performed for the step-function RNNs using the best-fit network for each biological sample and weight constraint (unconstrained, symmetric, or skew-symmetric). To isolate the fast recurrent dynamics, activity-dependent adaptation was disabled (*d* = 0) and external input was set to zero. Because the step-function model has 16 binary units, all 2^16^ possible activity states were enumerated. A state **r**^*^ was classified as a fixed point when it satisfied

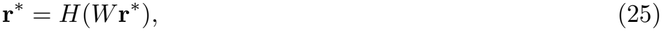

where *H*(·) is the binary step function. The all-zero state was excluded, and the number of non-zero fixed points was quantified for each best-fit network. For each non-zero fixed point, the maximum cosine similarity to the trial-averaged responses was computed and averaged across all non-zero fixed points. The shuffled controls were generated using the same permutation procedure as in Fig. 2o. Samples without non-zero fixed points were excluded from this similarity analysis.

## Acknowledgements

We thank Mr. Iori Morita at Tohoku University for the fabrication of the photomasks. This research was carried out at the Laboratory for Nanoelectronics and Spintronics, RIEC, Tohoku University. We used Claude (Anthropic) and ChatGPT (OpenAI) to improve the readability and language of the manuscript, including grammar, wording, and consistency of terminology. Both tools were also used to assist in writing and debugging the analysis code. All suggested edits and code were reviewed and verified by the authors, who take full responsibility for the content of this article.

## Author contributions

H.M., H.Y., and W.N. conceptualized the study. H.M., T.S. and W.N. acquired resources. H.M. and T.S. performed the investigation. H.Y., A.H.-I. and W.N. acquired funding. H.M. wrote the original draft of the manuscript; H.Y., T.S., A.H.-I. and W.N. contributed to manuscript review and editing.

## Supplementary figures

**Figure S1:**
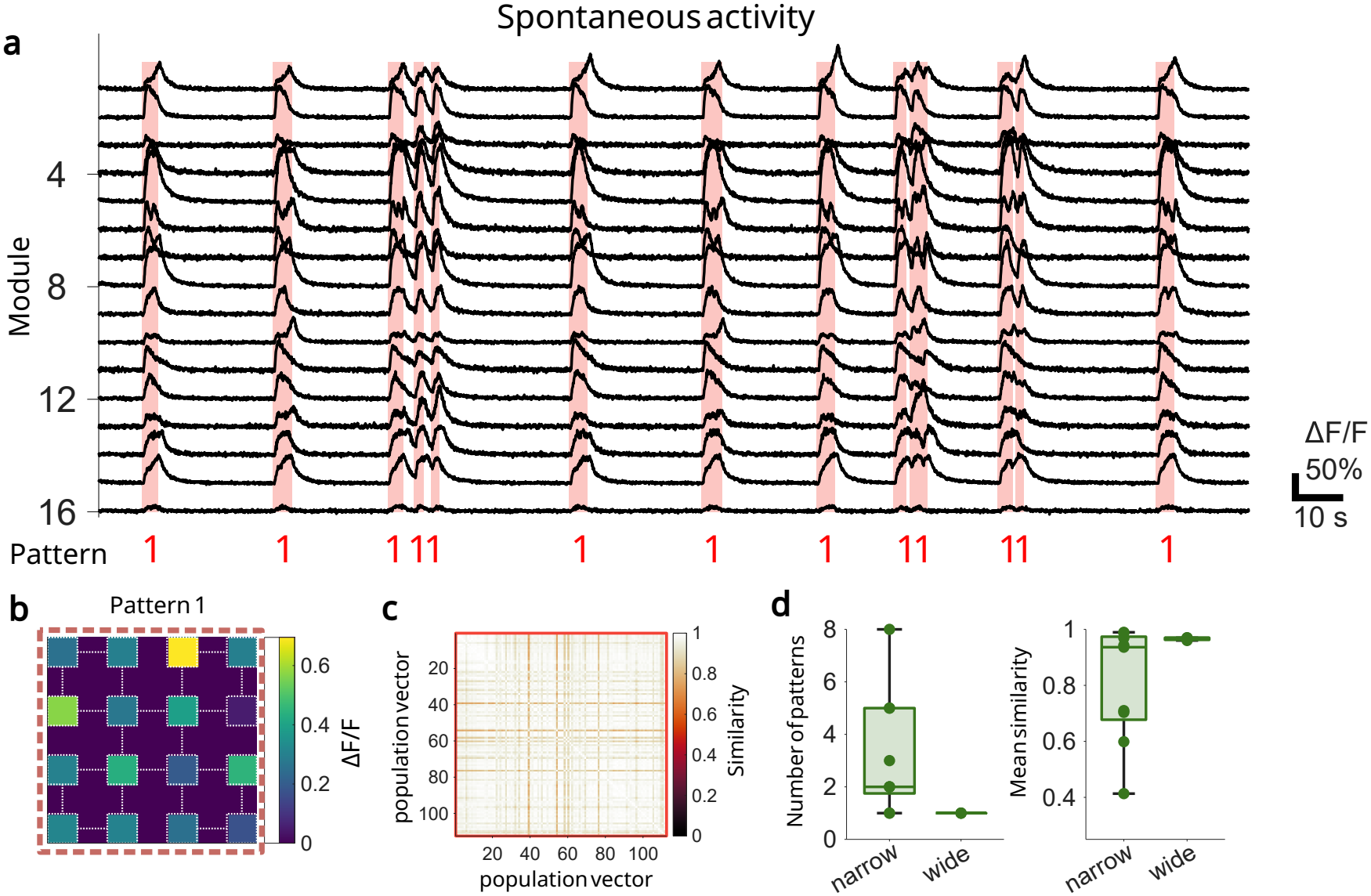
Spontaneous patterns in wide-channel networks. **a** Relative fluorescence traces of a representative sample with wide channels in spontaneous activity. **b** Spatial map of a detected spontaneous pattern. **c** Cosine similarity matrix between population vectors of spontaneous activity events. **d** Comparison of number of spontaneous patterns (left) and mean cosine similarity of population vectors (right) in narrow (*n* = 9) and wide (*n* = 3) microchannel networks.

**Figure S2:**
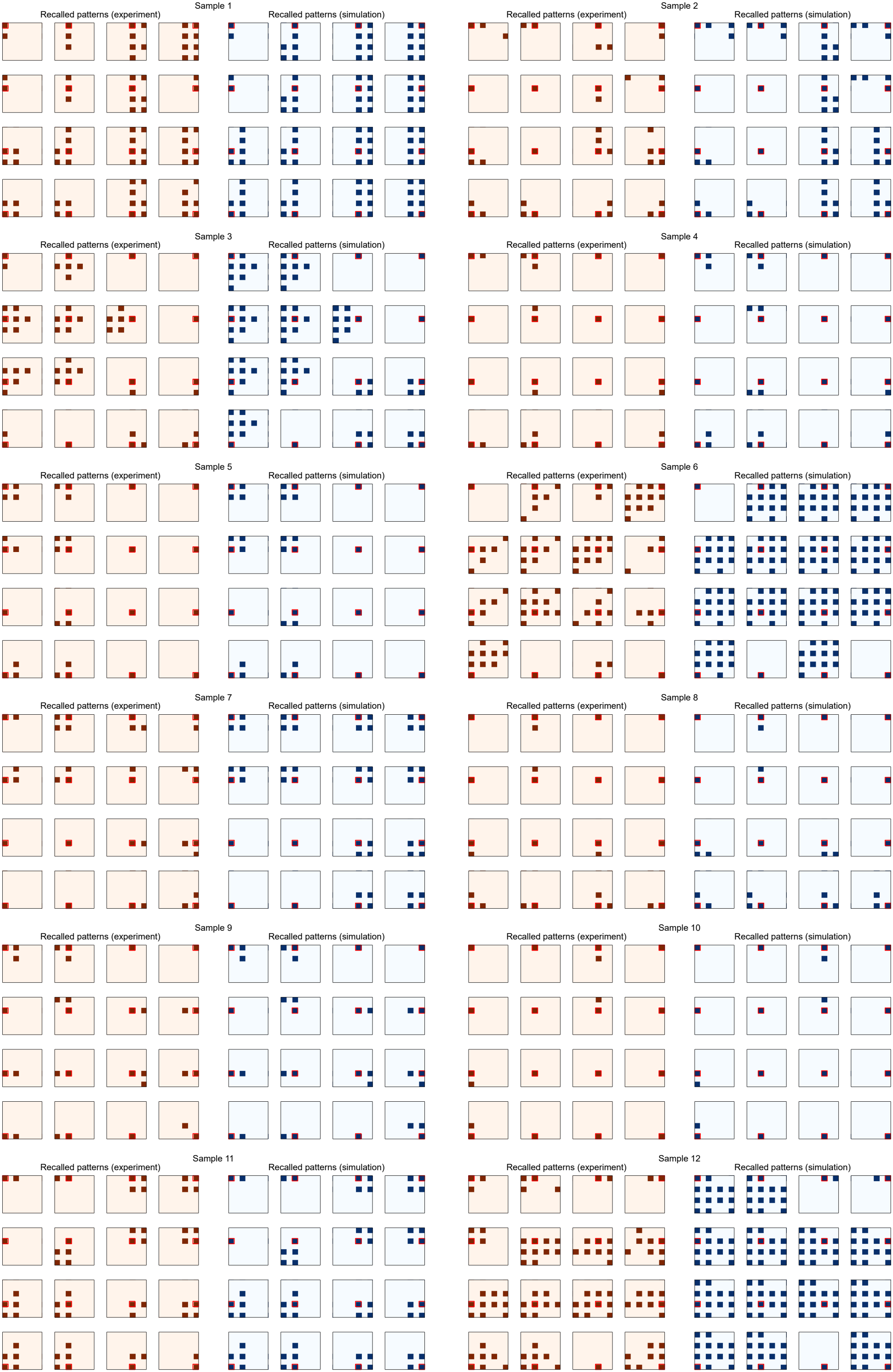
Spatial maps of recalled patterns in experiment and simulation, displayed all samples.

